# The susceptibility of influenza D virus to antiviral drugs

**DOI:** 10.64898/2026.12.15.774171

**Authors:** Junsen Zhang, Jenan Abdullah, Taylor Nichols, Sarah J. Cole, Sarah K. Walsh, Ed Hutchinson

**Author notes:** Correspondence to: Junsen Zhang [ ] and Ed Hutchinson [ ].

## Abstract

Influenza D virus (IDVs) was identified as a distinct genus of influenza virus using samples isolated from pigs in 2011. It has since been shown to be a widely distributed pathogen of multiple species, including pigs, cattle and small ruminants, with cattle considered to be its major reservoir. Although no productive human IDV infections have been reported, serological evidence suggests frequent human exposure. IDV can replicate in human cell cultures which, along with its close similarity to human influenza C virus, suggests that IDV may pose a zoonotic or pandemic risk. However, the only influenza antivirals currently available were developed for use against influenza A virus (IAV) and influenza B virus (IBV). In this study, we evaluated the *in vitro* susceptibility of IDV to a panel of influenza antivirals. Entry inhibitors that target the IAV M2 protein and egress inhibitors that target IAV and IBV NA proteins do not have corresponding targets in IDV. As expected, none of these drugs were effective against IDV below cytotoxic concentrations. The viral polymerase is more highly conserved, and drugs targeting IAV replication were effective against IDV. Favipiravir, which targets the highly conserved PB1 polymerase protein, had similar efficacy against IAV and IDV. Baloxavir, which targets the slightly less conserved PA/P3 polymerase protein, was effective against IDV, though not as effective as it was against IAV. These findings suggest that only a limited subset of existing influenza antivirals would be effective against IDV and highlight the importance of determining the antiviral susceptibilities of influenza viruses with the potential to become emerging infectious diseases.

## Introduction

Influenza D virus (IDV) was first detected in pigs in the United States in 2011 [1], and has since been reported globally in multiple animal species, including cattle, swine, small ruminants and other animals [2-4]. Cattle are considered to be the major reservoir of IDV [5]. In humans, evidence for IDV exposure is based on seroconversion. High seropositivity has been detected among farm workers and other individuals with occupational exposure to livestock in the United States [6, 7], Italy [8, 9], and China [10]. A recent study reported high IDV seroprevalence in urban populations in China, suggesting that exposure may not be limited to populations who have regular contact with livestock [10]. Additional evidence for the zoonotic risk of IDV includes detection in companion animals such as dogs and cats [11-13] and viral genetic material reported in environmental surveillance samples from airports, hospitals, and poultry farms [14-16]. Experimental airborne transmission of IDV has been demonstrated in a ferret model [10]. Although productive human infections with IDV have not yet been reported, several studies have shown that IDV can replicate in human respiratory cells, suggesting that it may have the capacity to replicate in human hosts [10, 17, 18]. Collectively, these findings highlight the broad host range of IDV and raise concerns about its zoonotic risk.

Influenza A viruses are well-known for their ability to cross species barriers and cause zoonoses and pandemics. Given the zoonotic potential of IDV, it is important to identify effective antivirals for use in the case of human infections. For this reason, we set out to evaluate the susceptibility of IDV to existing influenza antivirals. Current influenza antivirals have been developed for use against IAV and influenza B viruses (IBV) and have various modes of action, inhibiting viral polymerase activity during replication, receptor cleavage during egress, and ion channel activity during entry. In order to assess the susceptibility of IDV to existing antivirals we selected five compounds from these drug classes. We targeted the trimeric viral polymerase with favipiravir, which targets the RNA-dependent RNA polymerase activity of PB1 [19], and baloxavir, which targets the endonuclease activity of PA/P3 [20]. We targeted receptor cleavage with the neuraminidase (NA) inhibitors oseltamivir and zanamivir [21, 22]. We targeted ion channel activity with the M2 inhibitor amantadine [23]. We compared the *in vitro* antiviral activity of these drugs for IAV and IDV. To minimize confounding effects from drug-induced cytotoxicity, all compounds were tested within concentration ranges that maintained cell viability. We found that, among the drug classes tested, only polymerase inhibitors showed antiviral activity against IDV under non-cytotoxic conditions. We conclude that redeploying antivirals to treat IDV could be successful for a subset of existing drugs but would not be generally effective.

## Materials and Methods

### Cells and virus

Madin-Darby Canine Kidney (MDCK; ATCC) cells and Human Embryonic Kidney 293T cells (HEK293T; ATCC) were cultured in Dulbecco’s Modified Eagle Medium (DMEM; Gibco) supplemented with 10% foetal bovine serum (FBS; Gibco) and 1% penicillin-streptomycin (Gibco). The IAV A/Udorn/307/1972 (H3N2) was generated as previously described [24]. Briefly, HEK293T cells were transfected with a pHH21 12 plasmid reverse genetics system (kindly provided by Prof Paul Digard, Roslin Institute, University of Edinburgh) and the resulting virus was propagated on MDCK cells in virus growth media (VGM) consisting of DMEM supplemented with 1% penicillin–streptomycin and 1 µg/mL TPCK-treated trypsin. The IDV D/bovine/France/5920/2014 (kindly provided by Dr Mariette Ducatez, Université de Toulouse) was propagated on MDCK cells in VGM. Virus infectivity was determined by plaque assay in MDCK cells. IAV plaques were visualised by direct monolayer staining, except in the amantadine susceptibility assay. All IDV plaques, as well as IAV plaques from the amantadine susceptibility assay, were visualised by immunocytochemistry. For immunostaining, plaques were labelled using a custom sheep polyclonal antibody against NP (available from www.influenza.bio; third bleed used at 1/500), followed by an Alexa Fluor™ 568 donkey anti-sheep secondary (Thermo, used at 1/1000). Plaques were visualised using a Celigo imaging cytometer (Revvity).

### Antiviral compounds

Favipiravir (T-705; MedChemExpress) and baloxavir (Baloxavir acid; LKT Labs) were dissolved in dimethyl sulfoxide (DMSO; Sigma) to prepare stock solutions. Stock solutions were prepared to at least 1000× the highest working concentration, resulting in a final DMSO concentration of no more than 0.1% (v/v) in the culture medium. Stock concentrations were 318 mM for favipiravir, and 51.7 mM for baloxavir. Oseltamivir (oseltamivir acid; MedChemExpress), zanamivir (MedChemExpress) and amantadine (1-adamantanamine hydrochloride; MedChemExpress) were dissolved in phosphate-buffered saline (PBS; Gibco). The stock concentrations were 3.5 mM for oseltamivir, 30.1 mM for zanamivir, and 26.6 mM for Amantadine.

### Cytotoxicity assay

MDCK cells were seeded in 96-well plates and grown for 24 h to approximately 80% confluency. Cells were washed twice with PBS before treatment. Antiviral compounds were diluted to the indicated concentrations in VGM. The concentration ranges tested were 0.16–100 µM for favipiravir, 0.016–10 µM for baloxavir, 0.002–20 µM for oseltamivir, 0.001–10 µM for zanamivir, and 0.1–1000 µM for amantadine. In parallel, DMSO alone was tested at 1.5–12% (v/v, corresponding to 0.21–1.69 M) as a positive control for cytotoxicity. Cells were incubated with the indicated drug for 48 h, after which cytotoxicity was measured using a CytoTox-Glo™ Cytotoxicity Assay kit (Promega) according to the manufacturer’s instructions, with luminescence measured using a GloMax luminometer (Promega).

### Drug susceptibility assay

For susceptibility assays, compounds were used at the following concentration ranges: 0.098-50 µM for favipiravir, 0.002-1 µM for baloxavir, 0.002-1.0 µM for oseltamivir,0.010-5.0 µM for zanamivir, and 0.098-50 µM for amantadine.

For all drugs except amantadine, efficacy was assessed by reductions in viral titre. MDCK cells were seeded in 96-well plates and grown to approximately 80% confluency. Serial dilutions of the indicated compounds were prepared in VGM and split into aliquots; these were used for three independent infection replicates performed on separate plates. Cells were infected with IDV or IAV at a multiplicity of infection (MOI) of 0.001 plaque forming units (PFU) per cell. Mock-infected wells with drugs were included as negative controls. After 1 h of adsorption at 37°C, the inoculum was removed and cells were washed with PBS and replaced either with diluted drug or drug-free VGM. Supernatants were collected at 48 h post-infection and viral infectivity was titrated by plaque assay.

For amantadine, efficacy was assessed by reductions in plaque size. MDCK cells were seeded in 24-well plates and grown to confluent monolayers. Serial dilutions of amantadine were prepared in VGM and split into aliquots; these were used for three independent infection replicates performed on separate plates. Cells were pre-treated with the indicated concentrations of amantadine for 1 h at 37°C. In parallel, virus stocks were mixed with VGM containing amantadine at a 4:1 (v/v) ratio, such that the final amantadine concentration matched that applied to the cells, and incubated at 4°C for 30 min. The treated virus stocks were then diluted to 10^−4^– 10^−5^ in VGM containing the corresponding concentrations of amantadine and added to the pre-treated MDCK cells. After 1 h of adsorption at 37°C, the inoculum was removed, and cells were overlaid with 1.2% Avicel (Sigma) in DMEM supplemented with 1 µg/mL TPCK-treated trypsin, 1% penicillin–streptomycin, and the corresponding final concentration of amantadine.

After 48 h incubation, plaques were visualised by immunostaining and scanned using a Celigo Imaging Cytometer. Plaque size was analysed using the default Celigo colony analysis module, which was used to identify plaques and measure plaque area.

### Data and statistical analyses

All analyses are based on the mean of at least three independent experiments. Statistical analyses were performed using GraphPad Prism 11.0.2, and IC_50_ values were determined from normalized dose response curves by nonlinear regression analysis in GraphPad Prism v11.0.2. IC_50_ values were reported as the mean ± SD of three independent experiments.

## Results

### Cytotoxicity assessment and dose selection

To minimize potential confounding effects from drug-induced cytotoxicity, we first assessed the effects of our selected antiviral compounds in MDCK cells across a range of concentrations. DMSO alone was evaluated over a broader concentration range (1.5–12%, corresponding to 0.21–1.69 M), including concentrations we expected to be toxic.

Favipiravir, oseltamivir and zanamivir exhibited no detectable cytotoxicity within the tested ranges. In contrast, baloxavir was cytotoxic (defined here as cell viability falling below 85%) at concentrations above 2 µM, while amantadine became cytotoxic between 10 and 100 µM (Figure 1). Drug concentrations that allowed more than 85% cell viability were selected for infection assays.

**Figure 1:**
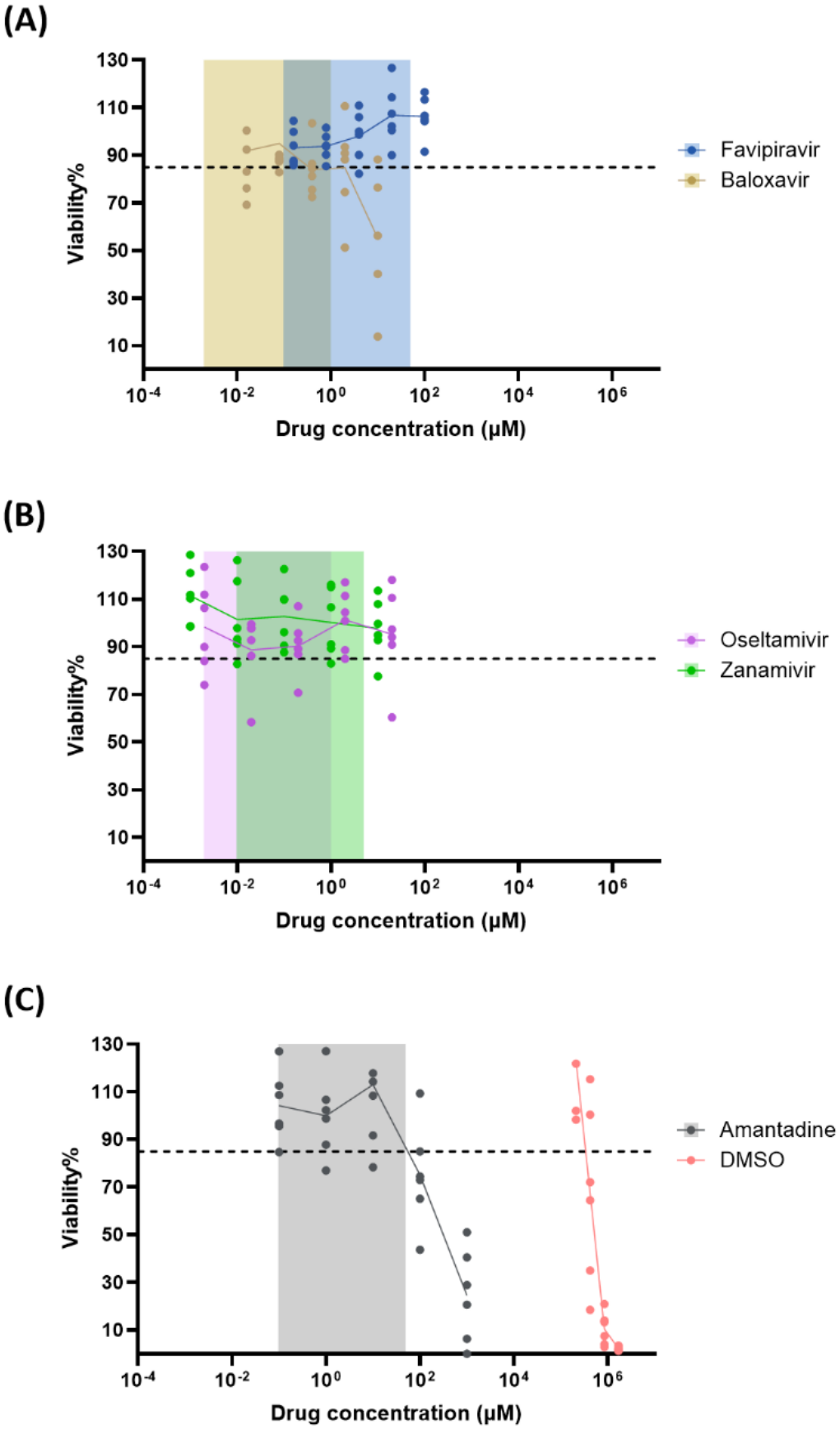
Cytotoxicity of drugs. MDCK cells were seeded at approximately 80% confluency and incubated in virus growth media with serial dilutions of **(A)** the polymerase inhibitors favipiravir and baloxavir, **(B)** the neuraminidase inhibitors oseltamivir and zanamivir, and **(C)** the M2 inhibitor amantadine, or DMSO. After 48 h, cell viability was assessed and normalised to untreated cells. The concentration ranges selected for subsequent infection experiments are indicated with shading. Data are shown from six independent repeats, with lines connecting the mean values; dashed lines show an 85% viability threshold.

### Polymerase inhibitors are the only class of influenza antiviral that are active against IDV

To assess susceptibility to approved influenza antiviral drugs, we tested a strain of IDV (D/bovine/France/5920/2014, from the D/OK lineage) and an IAV control (A/Udorn/307/1972 (H3N2), which is sensitive to all of the selected compounds). Drugs were tested within non-cytotoxic ranges (Figure 1). For the polymerase inhibitors and neuraminidase inhibitors drugs were applied to infected cells and the effects on virus production were monitored (Figure 2). For the entry inhibitor amantadine, the ability of plaques to spread in the presence of the drug was measured (Figure 3, Supplementary Figure S1). The IC_50_ values of each drug against IAV and IDV are given in Table 1.

**Table 1:** IC_50_ values of antiviral compounds against IAV and IDV.

| Virus | Mean IC<sub>50</sub> ± SD (nM) |  |  |  |  |
|  | Favipiravir | Baloxavir | Oseltamivir | Zanamivir | Amantadine |
|---|---|---|---|---|---|
| D/bovine/France/5920/2014 | 880 ± 89 | 24 ± 11 | ND | ND | ND |
| A/Udorn/307/1972 (H3N2) | 720 ± 260 | 5.0 ± 0.3 | 32 ± 5.0 | 210 ± 50 | 1600 ± 270 |

ND: not determined (no inhibition observed)

**Figure 2:**
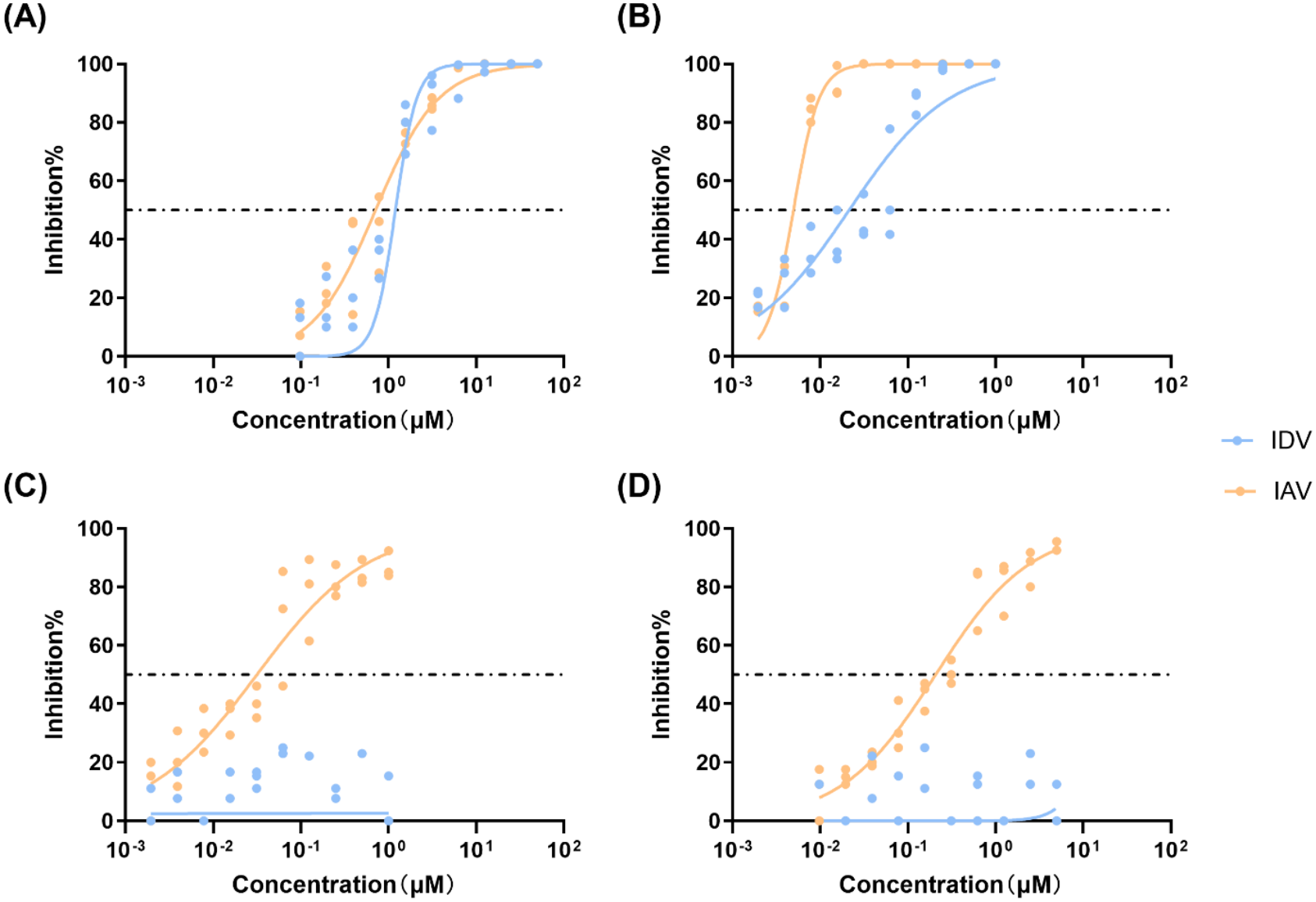
Antiviral activity of polymerase and neuraminidase inhibitors against IAV and IDV. MDCK cells were seeded at approximately 80% confluency, infected with IAV or IDV at an MOI of 0.001 PFU/cell, and then treated with **(A)** favipiravir, **(B)** baloxavir, **(C)** oseltamivir or **(D)** zanamivir. After 48 h, viral infectivity in the supernatant was determined by plaque assay. Data are shown from three independent repeats, with inhibition calculated with respect to a no-drug control. Dose response curves were fitted using nonlinear regression analysis of concentrations and normalised inhibition.

**Figure 3:**
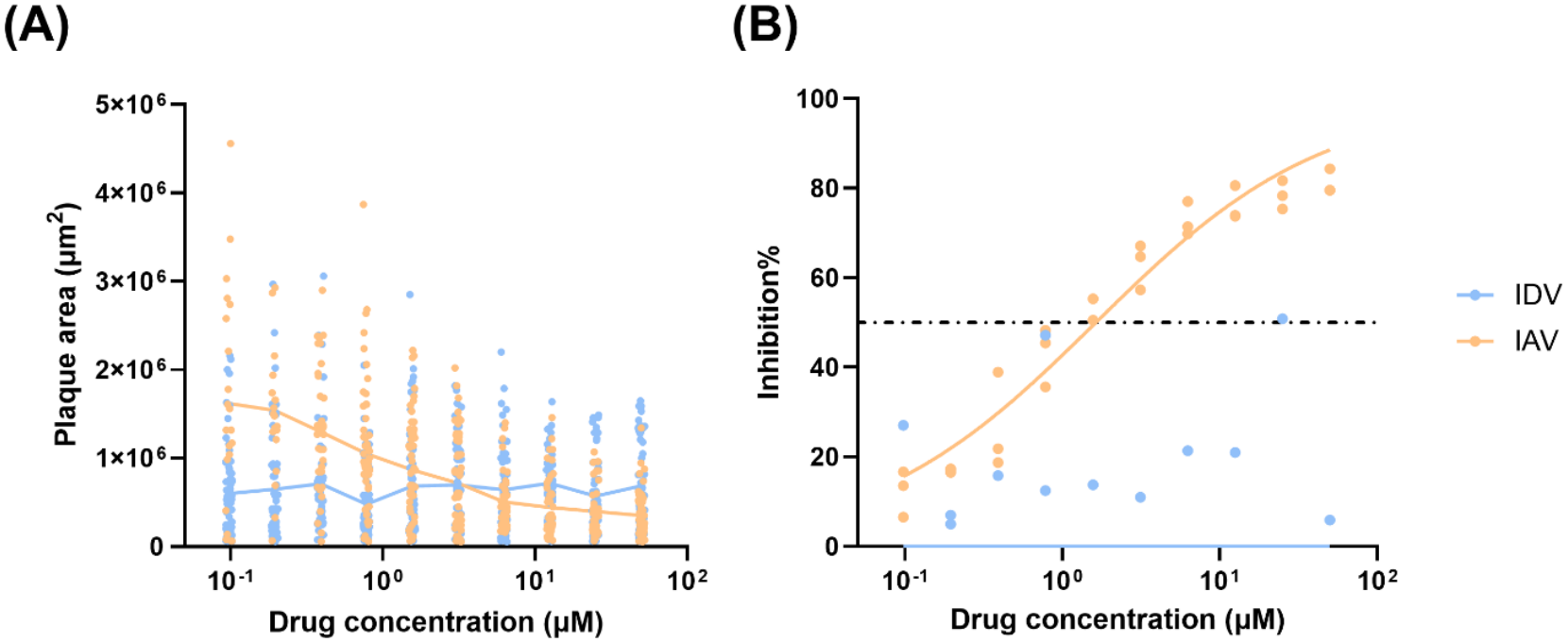
Antiviral activity of an M2 ion channel inhibitor against IAV and IDV. Stocks of virus and uninfected MDCK cells were pre-treated separately with the indicated concentrations of amantadine and then used to set up a plaque assay with the indicated concentrations of amantadine in the overlay. Plaques were visualised after 48 h. **(A)** Areas of individual plaques, with lines connecting the mean values at each drug concentration. **(B)** Normalised inhibition of mean plaque area, relative to the no-drug control. Dose response curves were fitted using nonlinear regression analysis of concentrations and normalised inhibition percentages. Data are shown from three independent experiments.

Both polymerase inhibitors were active against IDV and IAV. Favipiravir had similar efficacy against both viruses, while baloxavir was more effective against IAV than IDV (Figure 2A, B). However, the *in vitro* efficacy of favipiravir was less than that of baloxavir, and so inhibition of IDV replication required a greater concentration of favipiravir than of baloxavir. The neuraminidase inhibitors (Figure 2C, D) and amantadine (Figure 3) were all effective against IAV, but none of these drugs had measurable antiviral activity against IDV under the conditions tested.

## Discussion

Despite its broad circulation in domesticated animals, and evidence for frequent human exposures, IDV remains relatively under-studied since its discovery in 2011. Although there is not yet evidence for IDV productively infecting humans its similarities to an existing human pathogen (ICV) and evidence for frequent human exposure make it a plausible pandemic risk. It is therefore important to evaluate the susceptibility of IDV to current antiviral drugs.

There are currently three approved categories of influenza antiviral, all developed for use in influenza A or B viruses – polymerase inhibitors, neuraminidase inhibitors and ion channel inhibitors. Consistent with previous studies [10, 25-27], we found that polymerase inhibitors were the only class of drugs with antiviral activity against IDV. Previous studies of these drugs with IDV did not assess cytotoxicity, but our results show that they have antiviral effects outside of the cytotoxic range.

We failed to detect antiviral activity for neuraminidase inhibitors, which are currently the most widely-used class of influenza antiviral. This was not unexpected. These drugs act as competitive inhibitors, specifically targeting the binding site of the NA proteins of IAV and IBV, which cleave viral receptors to allow budding. IDV binds to a different receptor than IAV or IBV (9-*O*-acetylated sialic acids as opposed to unacetylated sialic acid) and cleaves the receptor with a different protein (HEF as opposed to NA). As a result, the drug target is absent in IDV, both at the level of the protein and the binding site itself [28].

We also failed to detect any activity of amantadine against IDV. This can be explained by the specificity of the drug binding site. Amantadine inhibits susceptible IAV strains by binding to sites in the transmembrane channel of the IAV M2 protein, and even a single mutation in this region can reduce susceptibility [29]. Indeed, adamantane resistance is already widespread among current IAV strains. Even for IBV, which is much more closely related to IAV than IDV, the amantadine site is not conserved and amantadine is not effective below adverse concentrations [30-32]. Although IDV encodes an M2-like protein, this differs substantially from IAV M2 in both length and sequence, explaining why amantadine is ineffective against IDV.

By contrast, the RNA-dependent RNA polymerase of influenza viruses is highly conserved [1, 33], increasing the likelihood of broad protection from antivirals. Favipiravir is a nucleoside analogue. After entering cells, it is converted into its active form, favipiravir-RTP, which mimics a purine nucleotide and inhibits RNA synthesis by the viral polymerase [34]. The fact that favipiravir is mimicking a substrate used by all influenza viruses is consistent with it exhibiting broadly comparable inhibitory effects against IAV and IDV. Baloxavir, in contrast, targets the endonuclease subunit of the polymerase, referred to as PA in IAV and IBV, and P3 in ICV and IDV. The key residues of the PA/P3 active site are highly conserved in influenza A, B and C viruses [35], and would be expected to be conserved in IDV though structural and functional analyses of this virus are limited. In IAV, baloxavir has been shown to interact with residues A20, Y24, K34, A37 and I38 within the PA endonuclease domain [26, 36]. Although the structure of baloxavir bound to the IDV P3 endonuclease domain has not yet been solved, a comparison of the structure of IAV PA-baloxavir complex with the structure of unbound IDV P3 clearly identifies the orthologues of the key binding residues (Figure 4). Comparing IAV PA to IDV P3, only one of the key residues is the same (Y24/Y28), while two are conservative substitutions (A20/V24 and I38/V38) and two are radical substitutions (K34/T34 and A37/S37). Recent studies have shown that substitutions at positions 24, 34, 37, 38 of IAV PA are associated with decreased susceptibility to baloxavir [37-40], while additional residues in IAV PA whose substitution has been reported to reduce baloxavir sensitivity, D27 and E199 [38, 41], also correspond to different residues, H31 and P183, in IDV P3. These differences likely explain the reduced sensitivity of IDV to baloxavir (Figure 4).

**Figure 4:**
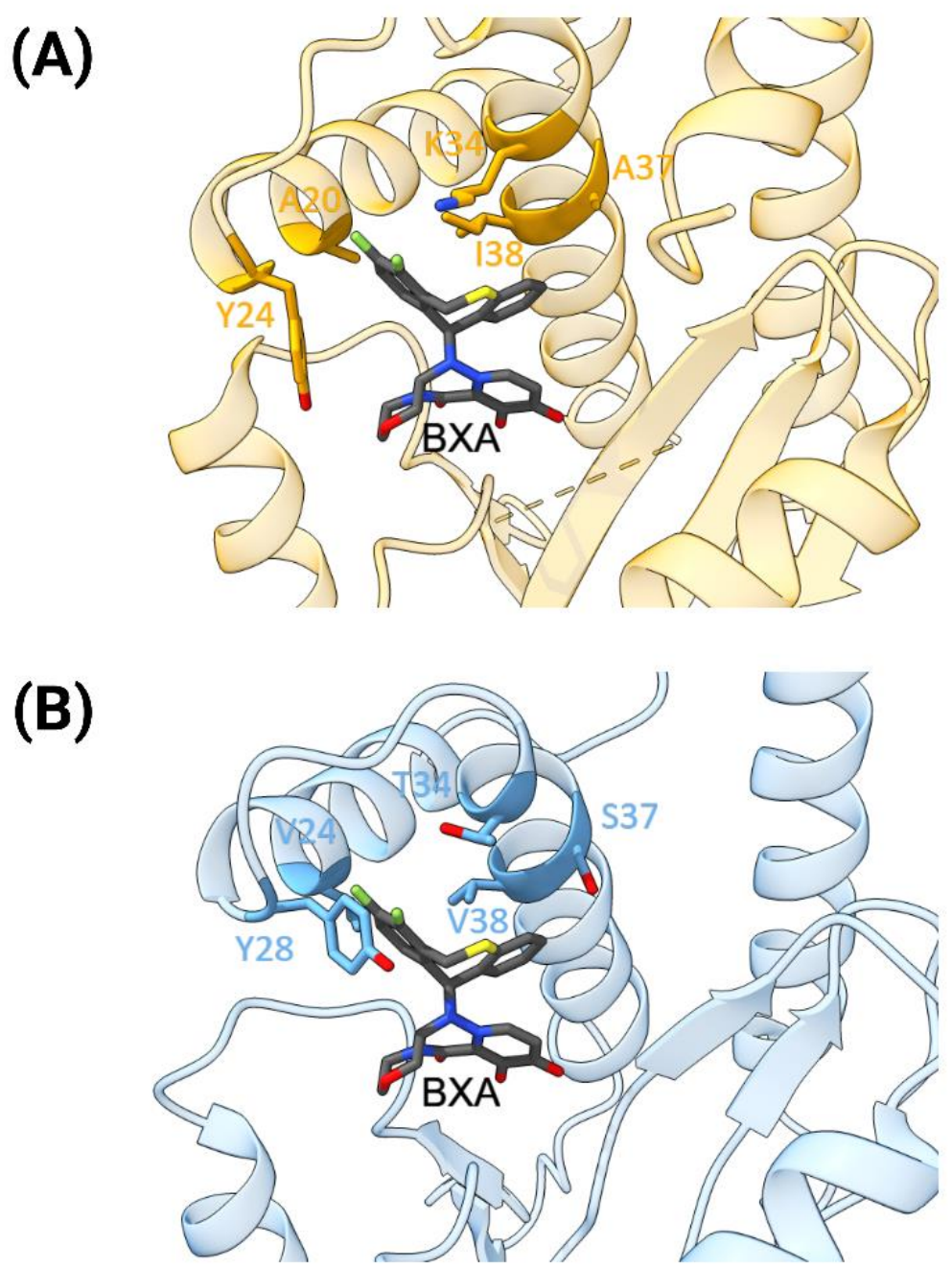
Structural comparison of the baloxavir binding pocket in IAV PA and IDV P3. Structural comparison of the baloxavir binding pocket of the PA protein from the IAV A/California/04/2009 (H1N1) (PDB: 6FS6) and the corresponding region of the P3 protein from the IDV D/swine/Oklahoma/1334/2011 (PDB: 6KV5) [33, 36]. (**A)** Experimentally determined co-crystal structure of IAV PA bound to baloxavir, showing residues surrounding the inhibitor. (**B**) The corresponding region of IDV P3, aligned to the structure in (A). Baloxavir, which was not included in this experimental structure, is shown in the position it occupies in the IAV PA structure. Orthologous residues are labelled in both structures. Structures were aligned and visualised with UCSF ChimeraX [42].

In summary, our findings indicate that *in vitro*, within non-cytotoxic concentration ranges, polymerase inhibitors are the only currently available class of anti-influenza drugs with activity against IDV. Molecular differences between IAV and IDV explain the lack of efficacy of neuraminidase and ion channel inhibitors against IDV, as well as the reduced efficacy of the polymerase inhibitor baloxavir. The effectiveness of favipiravir against IDV *in vitro* is encouraging information in the event of a future IDV pandemic, but it should be noted that at the time of writing favipiravir is not widely licensed for the treatment of IAV, and favipiravir resistance mutations can emerge in IAV in experimental studies[43, 44]. As such, the antiviral options for treating IDV remain very limited. Further development of antivirals is important for preparedness against the emergence of IDV as a zoonosis or potential pandemic pathogen.

## Author contributions

Conceptualisation JZ, SC

Formal analysis JZ

Investigation JZ, TN, JA

Data Curation JZ

Writing - Original Draft JZ

Writing - Review & Editing JZ, EH

Supervision JZ, SW, EH

Funding acquisition EH

## Acknowledgements

The authors acknowledge funding from the UK Medical Research Council (MRC) to E.H. [MC_UU_00034/1 and MC_PC_21023] and from the MRC and Department for Environment, Food and Rural Affairs as part of the consortium grant FluTrailMap-One Health [MR/Y03368X/1].

