## Supplementary Figure 1 for "The susceptibility of influenza D virus to antiviral drugs"

### Supplementary Information

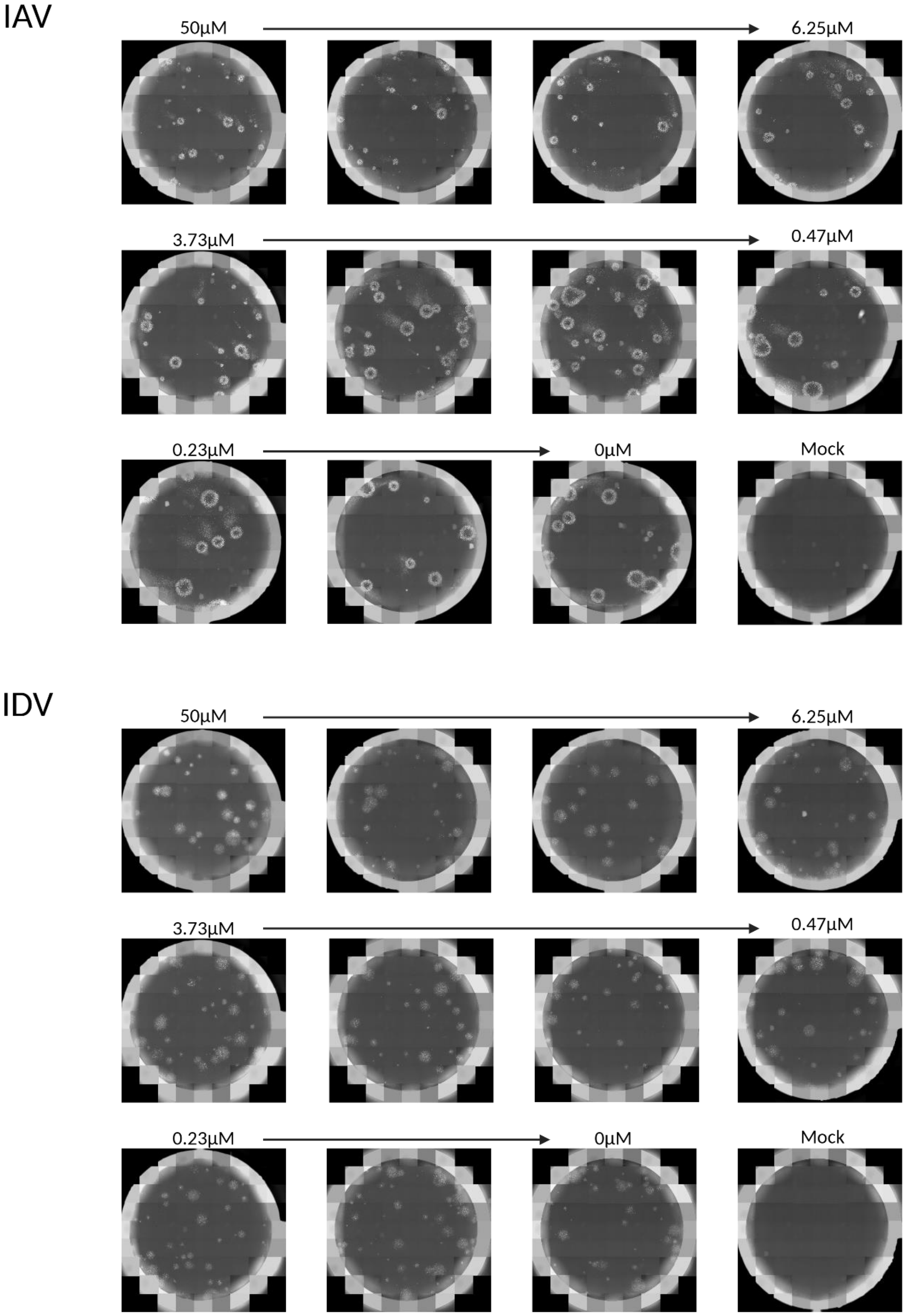


**Figure S1. Plaque size reduction of IAV and IDV by the M2 inhibitor amantadine in MDCK cells.** MDCK cells were treated with the indicated concentrations of amantadine and infected with IAV or IDV at $10^{-4}$ to $10^{-5}$ dilution. After 48 h, plaques were visualised by immunostaining and scanned using a Celigo Imaging Cytometer. Plaque area was measured using the default Celigo colony analysis module.
